# Ancient genomes reveal lineage turnover within a connected European cave bear metapopulation

**DOI:** 10.64898/2026.12.22.776091

**Authors:** Ioana N. Meleg, Javier Gonzalez, Federica Alberti, Ana García-Vázquez, Johanna L.A. Paijmans, Amelia Harvey, Alice Caldwell, Susanne Münzel, Nicholas Conard, Marius Robu, Aurora M. Grandal-d’Anglade, Guido Fritsch, Thomas B. Hildebrandt, Andrea Manica, Hervé Bocherens, Love Dalén, Michael Hofreiter, Axel Barlow

**Affiliations:** Emil G. Racoviță Institute, Babeș-Bolyai University, Clinicilor 5-7, 400006, Cluj-Napoca, Romania; Emil Racoviță Institute of Speleology of the Romanian Academy, Calea 13 Septembrie 13, 050711, Bucharest, Romania; Natural History Museum of Potsdam, Breite Straße 11/13, 14467 Potsdam, Germany; Institute of Biochemistry and Biology, University of Potsdam, Karl-Liebknecht-Str. 24-25, 14476 Potsdam, Germany; Instituto Universitario de Xeoloxía, Universidade da Coruña, ESCI, Campus de Elviña, 15008 A Coruña Spain; School of Environmental and Natural Sciences, Bangor University, Bangor, LL57 2DG, UK; University of Cambridge, Department of Zoology, Downing Street, Cambridge CB2 3EJ, UK; Institute for Archaeological Sciences, Eberhard Karls University of Tübingen, Hölderlinstrasse 12, 72074 Tübingen, Germany; Research Institute of the University of Bucharest, Panduri Road 90-92, 050663, Bucharest, Romania; “Sabba S. Ștefanescu” Institute of Geodynamics, Jean-Louis Calderon 19-23, 020032, Bucharest, Romania; Leibniz Institute for Zoo and Wildlife Research, Alfred-Kowalke-Strasse 17, 10315 Berlin, Germany; Freie Universität Berlin, Kaiserswerther Strasse 16-18, 14195 Berlin, Germany; Cluster of Excellence (EXC 3101): HUMAN ORIGINS - Excellence Cluster of Integrative Human Origins studies, University of Tübingen, Tübingen, Germany; Department of Geosciences, Biogeology, University of Tübingen, Germany; Senckenberg Centre for Human Evolution and Palaeoenvironments at the University of Tübingen, Germany; Cluster of Excellence (EXC 3121): TERRA – Terrestrial Geo-Biosphere Interactions in a Changing World, University of Tübingen, Tübingen, Germany; Centre for Palaeogenetics, Stockholm SE-106 91, Sweden; Department of Zoology, Stockholm University, Stockholm SE-106 91, Sweden; Department of Bioinformatics and Genetics, Swedish Museum of Natural History, Stockholm SE-104 05, Sweden

## Abstract

When one mitochondrial lineage replaces another at a site, it is often assumed that the newcomers replaced the resident population, although as a single, maternally inherited marker, mitochondrial DNA is not suitable to distinguish between population replacement and interbreeding combined with genetic drift. To distinguish between these possibilities, we analysed 24 ancient cave bear genomes, focusing on 19 large-bodied European cave bears from 45,000-28,000 years ago. We found that bears from different mitochondrial lineages were sometimes more closely related across their nuclear genomes than bears from the same mitochondrial lineage, questioning the power of mitochondrial DNA alone to be informative regarding past population dynamics. In Germany’s Ach Valley, the observed mitochondrial, x-chromosomal and autosomal patterns were consistent with newcomers interbreeding with residents during a turnover in maternal lineages. In Romania, distinct populations that succeeded one another over millenia based on both mitochondrial and nuclear evidence nevertheless showed evidence of gene flow. More generally, across central and western Europe, the strongest gene-flow signals linked neighbouring populations. Together, these findings support a picture of a cave bear metapopulation in which genetic connections extended across regions and through time as lineages and populations turned over locally. Long after a population network has, as in the case of the extinct cave bear, disappeared, palaeogenomes can reveal how its populations changed and interacted.

## Main

Shifts from one predominant genetic group to another in an ancient DNA time series are often interpreted as evidence of population replacement, independently of whether the groups are identified from mitochondrial ^1–4^ or genome wide data ^5^, and despite the fact that different demographic processes can produce patterns of genetic turnover ^6^. During Pleistocene climate oscillations, many species likely persisted as a metapopulation of geographically structured subpopulations whose ranges and connectivity changed repeatedly ^7–10^. At individual localities, local extinction and recolonisation, immigration and admixture, the spatial movement of genetic lineages, the fusion of previously separated populations or simply drift could all alter genetic composition through time.

Distinguishing among the demographic processes underlying genetic turnover requires comparisons across independent genetic loci. Mitochondrial DNA (mtDNA), long the workhorse of palaeogenetics, represents a single, non-recombining, maternally inherited locus with a small effective population size, making its lineage frequencies particularly sensitive to drift and introgression ^11–13^. Mitochondrial time series can document the appearance and disappearance of maternal lineages, including complete lineage replacement, but cannot unequivocally identify the demographic process responsible. In previous studies, comparisons with nuclear palaeogenomes have revealed both population continuity and gene flow behind patterns of mitochondrial turnover ^10,14–16^. Few studies, however, combine the temporal depth and geographic resolution needed to examine local lineage turnover alongside population structure and gene flow across regions.

Cave bears (*Ursus spelaeus* sensu lato) provide classic examples of both population replacement inferred from a change in mitochondrial haplotypes as observed in Germany’s Ach Valley ^17^ and of population succession documented by genome-wide data in Romania ^18^. Cave bears were widespread across Pleistocene Eurasia and are represented by a rich fossil record. Although several cave bear morphotypes are recognised from Late Pleistocene Europe ^19^, the largest-bodied and most widely distributed forms have been assigned to two taxonomic units based on morphology and mitochondrial DNA: *Ursus spelaeus spelaeus* in the west and *Ursus ingressus* in the east, forming a broad contact zone around present-day western Germany and France ^20^. Mitochondrial phylogeny suggests these forms are distantly related, with each sharing more recent mitochondrial ancestry with smaller-bodied, geographically restricted morphotypes ^19^. Several examples of regional turnover among coeval, cospatial mitochondrial clades have also been documented. For example, mitochondrial data from the Ach Valley, Germany, described a rapid replacement of the local *spelaeus* mitochondrial lineage by the *ingressus* lineage during the Late Pleistocene^21^. Similarly, in Romania, the temporal succession of *ingressus* mitochondrial clades was interpreted as a series of population replacements ^18^.

These taxonomic and demographic interpretations assume that mitochondrial haplotype groups correspond to biological populations. However, a recent palaeogenomic study showed that a cave bear from Spain carrying a *spelaeus* mitochondrial haplotype was nested within the nuclear genomic diversity of cave bears carrying *ingressus* haplotypes ^18^. This finding calls into question whether the divide between *spelaeus* and *ingressus* extends beyond the maternally inherited mitochondrial lineage. For this reason, hereafter we use *spelaeus* and *ingressus* solely to denote mitochondrial haplotype groups and refer collectively to the European cave bears carrying these haplotypes as large-bodied European cave bears.

In this study, we compare mitochondrial, autosomal and X-chromosomal variation in cave bears sampled across Europe and over a time span of approximately 17,000 years (∼45-28 ka BP) to test how closely mitochondrial haplotype groups track nuclear population structure and to place local genetic turnover within a broader reconstruction of gene flow in space and time. We find repeated shifts in local genetic composition, with signatures of past admixture linking populations across both space and time.

## Results and Discussion

We analysed 19 nuclear genome datasets from large-bodied European cave bears, sampled across Spain, Germany, Austria and Romania between ∼45,000 and 28,000 years ago (Fig. 1); five were newly generated and 14 were previously published. For phylogenetic context, we included five additional published genomes: an Austrian *eremus*, a Urals individual carrying an *ingressus* mitochondrial haplotype but assigned to *kanivetz* on morphological and nuclear evidence ^22^, and three non-European representatives - *rossicus* (Urals), *kudarensis* and *praekudarensis* (Caucasus) (see ^22^ for details). The complete dataset thus comprised 24 cave bears (Table S1).

**Figure 1.**
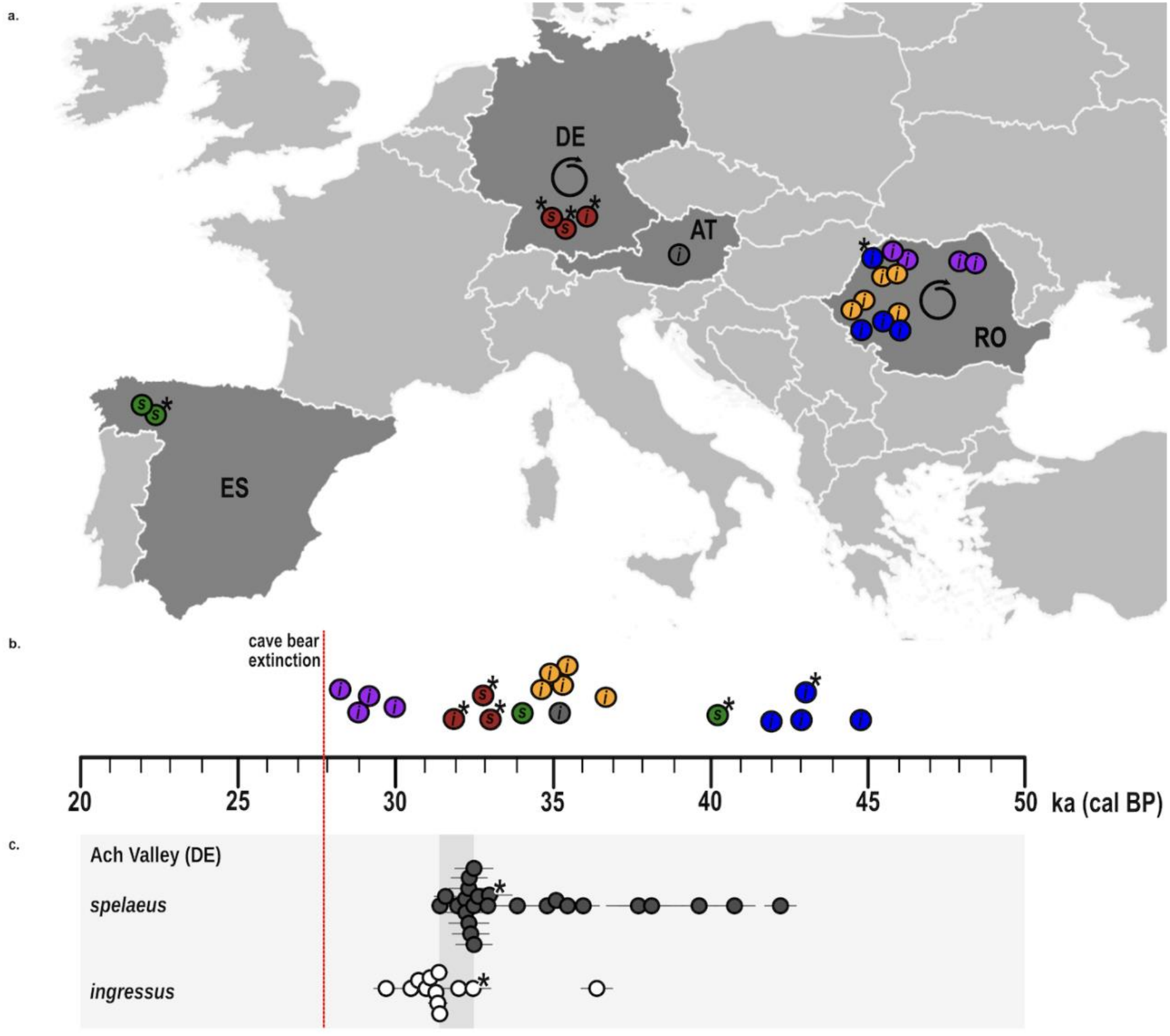
Geographic (a) and temporal (b) distribution of the sampled large-bodied European cave bears included in the dataset, and (c) haplogroup turnover documented in the Ach Valley^20^. (a, b) s, *spelaeus* mitochondrial haplotype group; i, *ingressus* mitochondrial haplotype group. Romanian samples are coloured according to temporal group, as inferred in ^18^. Asterisks indicate samples generated in this study. (a) Circular arrows indicate regions where previous studies proposed population replacement between *spelaeus* and *ingressus* in Germany ^17,21^, and population turnover among temporally distinct cave bear populations in Romania ^18^. (c) Calibrated ages of Ach Valley cave bears with mitochondrial haplotype assignments (^20^; ^14^C ages recalibrated with IntCal20). Asterisks indicate individuals for which we generated nuclear genome data in this study. Points show the midpoint and bars the 2σ (95.4%) calibrated range; The grey band marks the interval in which the last *spelaeus* and the first *ingressus* haplotypes overlap (32.5-31.4 ka cal BP).

The mitochondrial tree recovered previously described relationships ^19,20,23^, placing *ingressus* haplotypes with *kanivetz* and *rossicus*, and *spelaeus* haplotypes with *eremus*, thereby splitting large-bodied European cave bears between two mitochondrial clades (Fig. 2a). In contrast, in both the autosomal and X-chromosomal trees, large-bodied European cave bears formed a monophyletic group with *kanivetz* as its sister lineage (Fig. 2b,c), consistent with previous nuclear analyses ^22^. Within the European group, *spelaeus* carriers fell into two separate clades in the autosomal tree whereas they formed a single clade nested among *ingressus* carriers in the X-chromosomal tree. Thus, the *spelaeus*-*ingressus* mitochondrial divide was not mirrored by either autosomal or X-chromosomal relationships.

**Figure 2.**
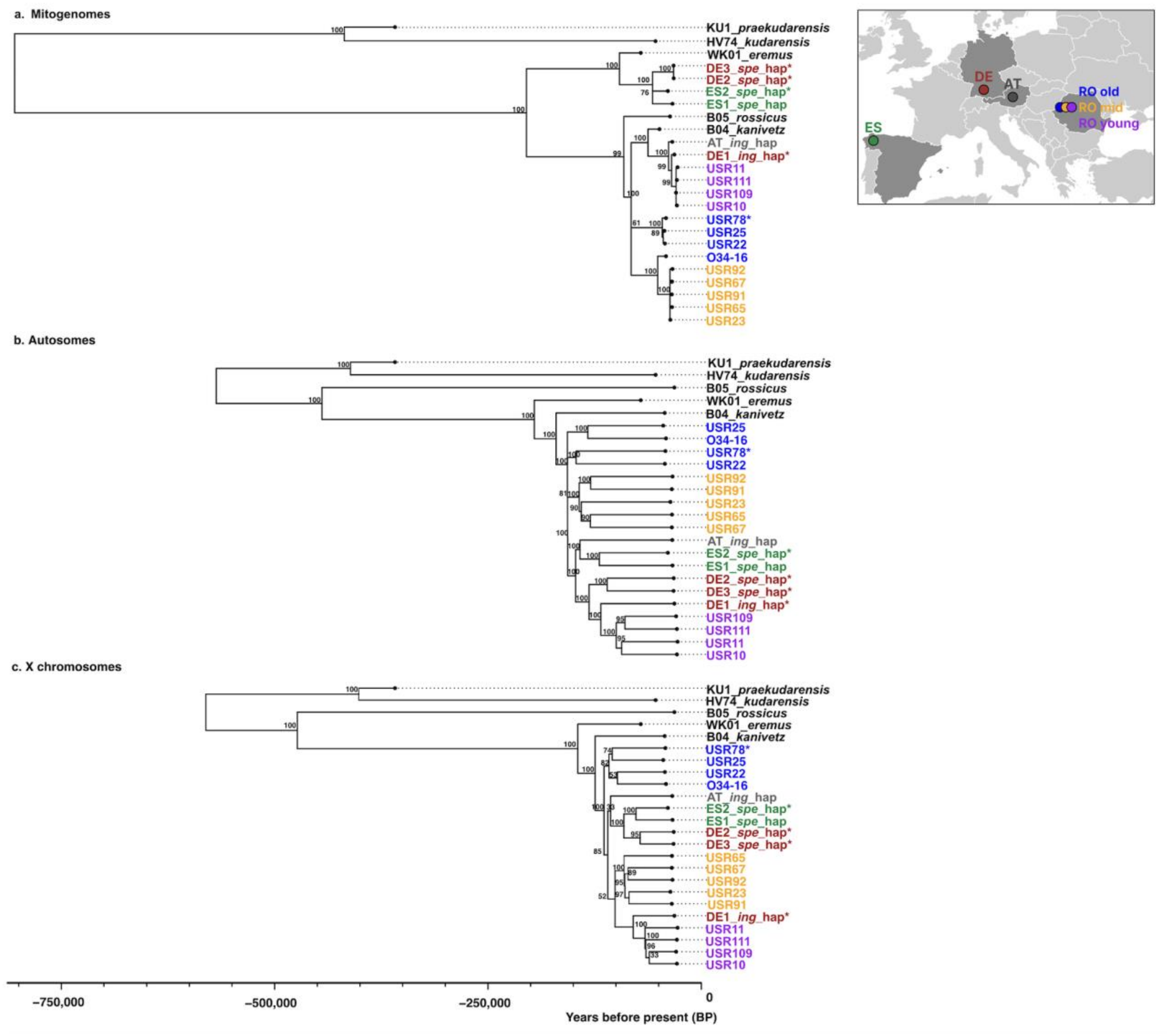
Dated phylogenies reveal temporal turnover and lineage-associated mitochondrial and X-chromosomal structure. **a**. Dated mitochondrial phylogeny showing two principal mitochondrial clades, corresponding broadly to *ingressus* and *spelaeus* lineages. **b**. Dated autosomal phylogeny of cave bear genomes. Romanian individuals occur in three major clades that are largely non-overlapping in time, indicating repeated regional turnover among long-established lineages. **c**. X-chromosomal phylogeny. In contrast to the autosomes, Ach Valley individuals retain lineage-associated X-chromosomal structure: individuals carrying *spelaeus* mitochondrial haplotypes group with Spanish *spelaeus*-associated bears, whereas the individual carrying an *ingressus* haplotype falls closer to Romanian *ingressus*-associated populations. Romanian individuals, all carrying *ingressus* mitochondrial haplotypes, are coloured according to temporal group; other individuals from the *spelaeus*-*ingressus* radiation are labelled by two-letter country code and mitochondrial haplotype group assignment (*ing-ingressus*, *spe - spelaeus*). Asterisks indicate samples generated in this study. The inset map shows the sampling regions, coloured as in the phylogenies.

### A local population transition “caught in the act” in Germany

In the Ach Valley, Germany, genomic data provide a rare snapshot of population structure during a documented episode of mitochondrial turnover, capturing this discordance at a single locality. Among the three cave bears sampled for genomic sequencing, two individuals carry *spelaeus* mitochondrial haplotypes and the third possesses an *ingressus* haplotype. All three fall within the interval of mitochondrial turnover, with the *ingressus*-haplotype individual towards the younger end of the range (Fig. 1). This pattern was previously interpreted as replacement of the local *spelaeus* lineage by *ingressus*^21^. The autosomal phylogeny instead places all three individuals within a clade alongside younger Romanian cave bears possessing *ingressus* haplotypes (100% bootstrap support), that is phylogenetically distant from Spanish cave bears possessing *spelaeus* haplotypes (Fig. 2b). Principal component analysis reinforces their nuclear similarity, positioning all three German cave bears closely together, intermediate between the Spanish and youngest Romanian cave bears (Fig. 3a). We then tested whether the two *spelaeus* carriers shared more derived alleles with one another than either did with the *ingressus* carrier. None of the three autosomal D-statistic comparisons showed a significant asymmetry (Fig. 4). Together, the autosomal data provide no evidence that the *ingressus*-haplotype bear belonged to a population different from that of the two s*pelaeus* carriers.

**Figure 3.**
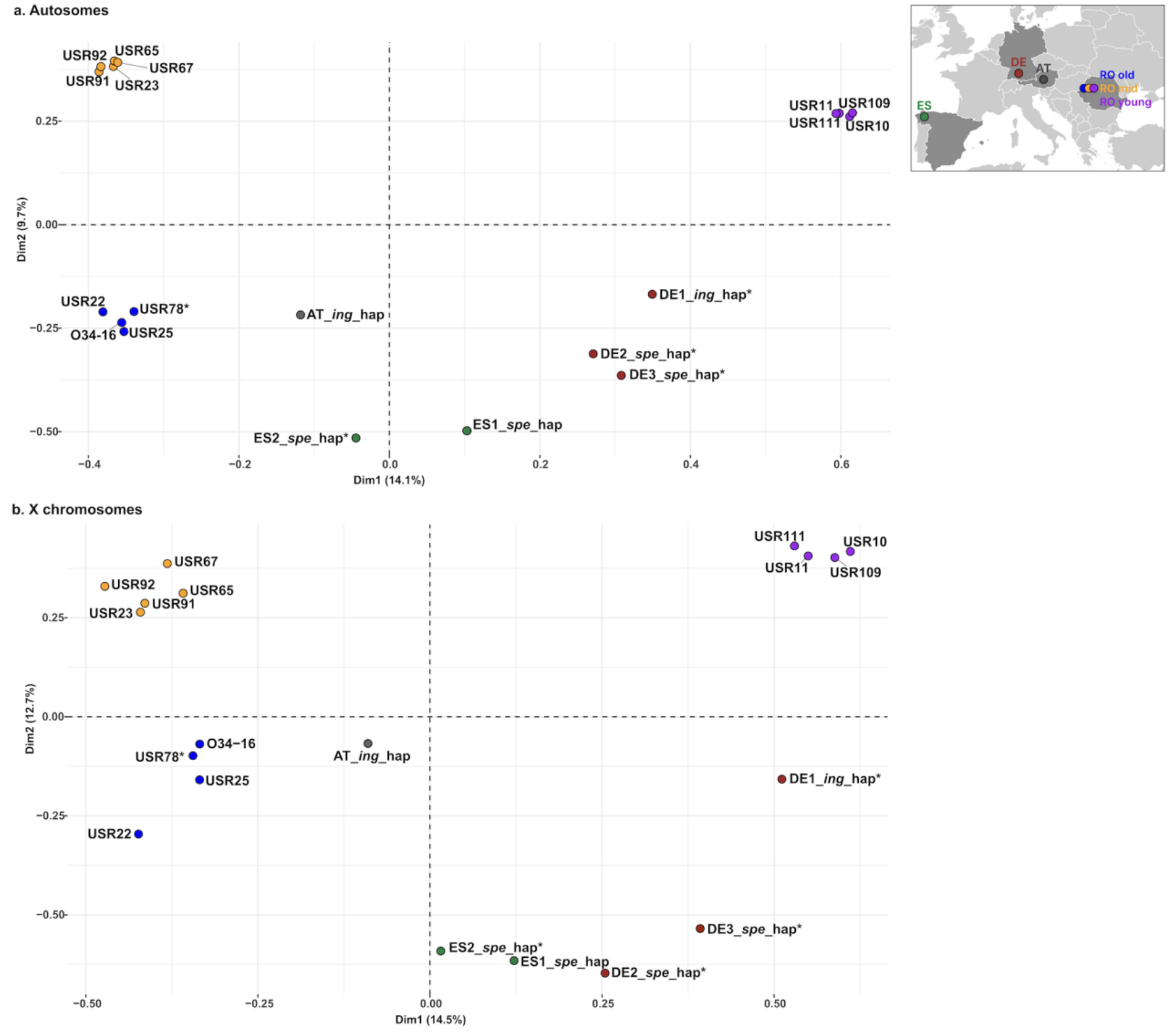
Autosomal and X-chromosomal PCA show contrasting structure in Ach Valley and temporal structure among Romanian cave bears. **a**: Autosomal PCA of European cave bear genomes based on 1,255,407 informative sites. **b**. X-chromosomal PCA of the same individuals based on 24,477 informative sites. Romanian individuals, all carrying *ingressus* mitochondrial haplotypes, are coloured according to temporal group; other individuals are labelled by two-letter country code and mitochondrial haplotype group assignment (*ing - ingressus*, *spe - spelaeus*). The Ach Valley individuals (DE1-DE3) cluster closely in the autosomal PCA but show greater separation in the X-chromosomal PCA, indicating different levels of structure in autosomal and X-linked variation. Romanian individuals form temporally structured groups, consistent with successive genetically differentiated populations occupying the region through time. Asterisks indicate samples generated in this study. The inset map shows the sampling regions, coloured as in the PCA.

**Figure 4.**
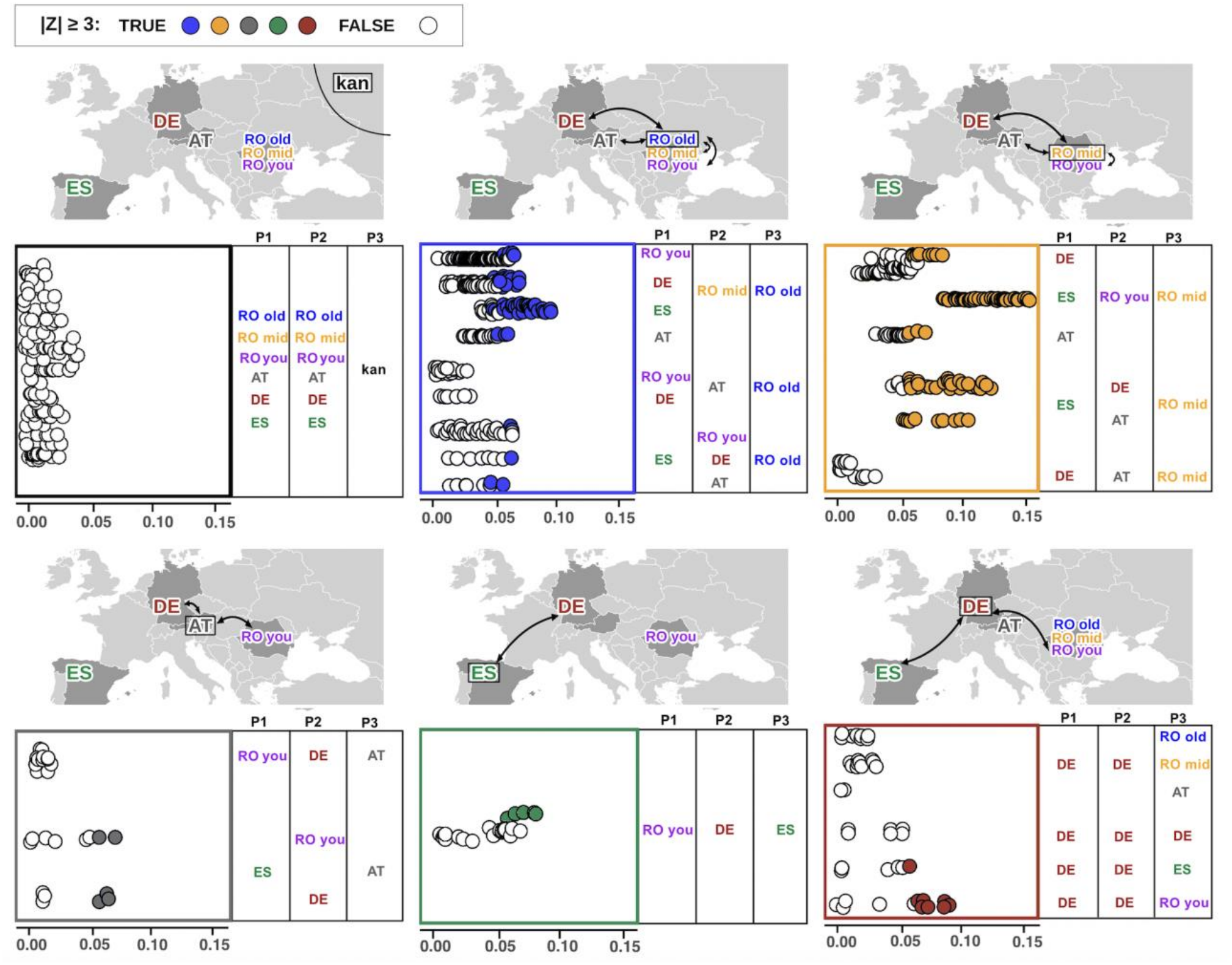
D-statistics support geographically and temporally structured allele sharing. Significant signals occur among temporally successive Romanian populations (RO old, RO middle-aged, and RO young) and among geographically proximate European populations labelled by two-letter country code, whereas tests involving *kanivetz* (kan) provide no evidence for substantial differential allele sharing with the European *spelaeus-ingressus* radiation. D-statistic combinations were selected according to their congruence with the inferred tree topology. The candidate involved in admixture is outlined in black on the map. Asterisks indicate samples generated in this study.

Unlike the autosomes, X-chromosomal variation retains evidence of mitochondrial lineage-specific ancestry within the Ach Valley population. The two Ach Valley cave bears carrying *spelaeus* mitochondrial haplotypes cluster with the Spanish *spelaeus-haplotype* cave bears (100% bootstrap support). The Ach Valley cave bear carrying an *ingressus* haplotype falls outside this clade and groups with Romanian individuals also possessing *ingressus* haplotypes (100% bootstrap support) (Fig. 2c). The X-chromosomal PCA supports these contrasting relationships (Fig. 3b).

The retention of X-chromosomal structure alongside greater autosomal similarity is consistent with population fusion followed by differential homogenisation across genomic loci. Because the X chromosome has a stronger female-inheritance component, its ancestry is expected to homogenise more slowly than autosomal ancestry, particularly under male-biased gene flow. Such a process is plausible given female philopatry and male-biased dispersal in *Ursidae* ^24–27^. The Ach Valley individuals thus retain evidence that genomic homogenisation was incomplete. A similar decoupling between autosomal and mtDNA/X-chromosomal signals has recently been reported in red deer ^28^, where mitochondrial and X-linked phylogenies were largely concordant but contrasted with autosomal relationships.

### Temporal population structure and connectivity in Romania

Previous genomic analyses of Romanian cave bears identified three temporally structured populations ^18^. We expanded this time series with two additional genomes, one newly generated here and one previously published. Both additional individuals fall within the temporal ranges and nuclear genomic groups defined previously, confirming the established temporal population structure (Fig. 2b). The autosomal PCA resolves the same three genetic populations (Fig. 3). Individuals from these populations date to approximately 45 ka, 36 ka, and 29 ka, respectively, and all three populations are geographically widespread and show considerable spatial overlap. Individuals belonging to the same population occur across geographically distant cave sites, whereas individuals from different populations occur in the same cave at different times. Together, the expanded dataset confirms that Romanian cave bear population structure was primarily temporal rather than local and was broadly concordant across genomic compartments. The autosomal and X-chromosomal data recover the same three temporal populations, and mitochondrial relationships also largely follow this structure despite the paraphyly of the oldest group. However, in the mitochondrial tree, one individual from the oldest group is more closely related to the middle group than to the other members of its own group. Some maternal ancestry may therefore have persisted across the shift from the oldest to the middle population. A similar mismatch between mitochondrial and nuclear groupings has been reported in extinct cave and extant spotted hyenas ^29^. Significant D-statistic tests nevertheless link all three temporally structured populations: individuals from the oldest population show excess allele sharing with individuals from both the middle and youngest populations, and excess allele sharing is also detected between the middle and youngest populations (Fig. 4). These signals show that the three populations remained genetically connected through time, rather than representing a sequence of complete population replacements.

The contrast with the Ach Valley may reflect the different stages and timescales captured by the two records. In the Ach Valley, X-chromosomal relationships retain haplotype-associated structure not seen in the autosomes, and the sampled individuals fall within the interval of mitochondrial turnover. In Romania, the genomes represent populations separated by several millennia but do not sample the transitions between them, when contact and gene flow may have occurred. The greater concordance among genomic compartments in Romania therefore does not exclude admixture or sex-biased gene flow; instead, the two records may capture different stages of the same process of population contact and genomic homogenisation.

### Spatial and temporal connectivity support a continent-wide metapopulation before extinction

At a deeper timescale, the concentration of basal lineages among the Romanian samples in the autosomal and X-chromosomal phylogenies points to an important role for Eastern Europe in the early diversification of the *spelaeus-ingressus* group. This is consistent with previous evidence for an eastern origin and subsequent westward expansion ^30^, although denser sampling and the inclusion of older specimens may partly explain this concentration. Together, the inferred expansion and the autosomal affinities linking cave bears across regions and periods suggest repeated interactions among geographically and temporally structured populations, raising the possibility of a continent-wide metapopulation.

A geographically structured metapopulation connected by gene flow predicts stronger allele sharing between populations that are close in time or space. We tested this prediction using autosomal D statistics among the sampled large-bodied European cave bear individuals and the Urals *kanivetz* specimen, and summarised the resulting patterns by population (Fig. 4).

Within Europe, the D-statistic results reveal complementary temporal and spatial patterns. In Romania, excess allele sharing links successive temporal populations, indicating genetic connectivity through time. Across central and western Europe, admixture signals are consistently strongest between geographically neighbouring populations relative to distant ones. The Austrian specimen exemplifies this nearest-neighbour pattern, with its strongest signals of excess allele sharing involving the geographically closest sampled populations. The Ach Valley bears show broader connections: significant tests reveal excess allele sharing with the Spanish population and with each of the three Romanian populations, consistent with ancestry shared with several European groups and with their position in genetic analyses found between east and west. Published mitochondrial data showing that *ingressus* haplotypes were present in the French Jura before the Ach Valley turnover ^20^ further place this local transition within a wider, geographically structured distribution of lineages.

This within-European connectivity contrasts with the Urals *kanivetz* specimen, for which no differential allele sharing with any large-bodied European cave bear was detected. The absence of detectable gene flow supports genetic isolation following their divergence at approximately 296 ka. This provides an upper limit for the subsequent diversification of the European group, whose first split we estimate at approximately 248 ka.

Together, the temporal and spatial structure of allele sharing supports a continent-wide metapopulation of large-bodied European cave bears. Our sampling is focused on four regions, but it spans the key cave bear regions of the Carpathian and Alpine mountain systems and extends westwards to the Iberian Peninsula and eastward to the Ural mountains. The Carpathian and Alpine systems may have acted as centres of persistence and dispersal, with intermediate populations maintaining connectivity among eastern, central and western Europe. Comparable dynamics are seen in black bears on montane habitat islands in the Chihuahuan Desert, where local extirpation and recolonisation are coupled with dispersal-mediated connectivity among populations ^31^. At a broader scale, this organisation resembles geographically structured gene flow documented in Pleistocene human populations ^32^ and is consistent with the broader role of southern and montane refugia in shaping the phylogeographic structure of European Pleistocene mammals ^33^.

Our results support a geographically structured metapopulation of large-bodied European cave bears before extinction. This perspective changes how we infer population loss from local genetic records. When a genetic group disappears from a site, parts of its ancestry can be traced in later populations at that site and across the surrounding region. Sampling genomes densely across a species’ range and through time provides the resolution needed to move beyond a static picture of population structure and reconstruct the interactions that shaped it, as connections among populations formed, persisted or were lost.

## Methods

### Section 1. Sample details

#### Romanian sites (Carpathians)

We analysed 13 cave bears from seven caves in the Romanian Carpathians (Table S1). The previously described Romanian time series comprised 11 individuals from five caves and revealed three temporally structured populations ^18^. These individuals came from Măgura and Onceasa in the Apuseni Mountains (two from each cave), Răsuflătoarei in the Anina–Banat Mountains (n = 2), Cioclovina Uscată in the Șureanu Mountains (n = 3) and Lelici in the Maramureș Mountains (n = 2). We expanded this series with a published genome from Peștera cu Oase in the Anina–Banat Mountains (O34-16) ^34^ and one newly generated genome from Ciur-Ponor Cave. Ciur-Ponor Cave lies near Roșia, Bihor County, in the Apuseni Mountains at 483 m a.s.l. and forms part of an extensive karst system on the Runcuri Plateau ^35^. In 2016, a rich cave bear assemblage was discovered in a side passage known as Affluent 1. Well-preserved cranial and postcranial remains occur both on the sediment surface and embedded within alluvial deposits.

#### German site, Ach Valley (Hohle Fels)

The Ach Valley is located in south-western Germany, in Baden-Württemberg on the Swabian Jura (534 m a.s.l), between Blaubeuren and Schelklingen near Ulm. Hohle Fels, the Ach Valley site represented by our dataset, contains abundant cave bear remains from a well-dated stratigraphic sequence, with the high proportion of cub and juvenile remains suggesting repeated use for hibernation ^21^. Previous palaeogenetic and zooarchaeological studies have described the Ach Valley as a contact zone between *Ursus spelaeus* and *Ursus ingressus*, with later *ingressus* presence interpreted as a replacement or partial replacement of local *spelaeus* populations ^17,21^.

#### Spanish site (A Ceza Cave)

A Ceza Cave is located near Noceda (Folgoso do Courel, Lugo, northwestern Spain) at 1,040 m a.s.l. in the Serra do Courel. This mountainous region preserves abundant Pleistocene cave bear remains, with cave bears preferentially occupying caves at relatively low elevations overlooking valley floors, whereas brown bear remains are generally restricted to higher-altitude caves above 1,100 m a.s.l. A Ceza Cave is an approximately 840 m-long karst cave preserving an important Late Pleistocene cave bear (*Ursus spelaeus*) assemblage, including males, females and cubs. Radiocarbon dates indicate cave bear occupation between approximately 42 and 39 ka cal BP ^36^.

#### Comparative dataset

The newly studied samples were compared to published cave bears from Georgia (*praekudarensis*), Armenia (*kudarensis*), Austria (*eremus* and *ingressus*), Russia (*kanivetz*), Spain (*spelaeus*) and Romania (*ingressus*) to identify key introgression events that contributed to the depicted patterns. The brown bear has been used as an outgroup for admixture analysis. Details of samples are provided in Table S1.

### Section 2. Laboratory methodology

#### Ancient DNA extraction and library preparation

Petrous bones are known to yield higher endogenous content compared to other bones ^37^ and were used in this study for DNA extraction. Ancient DNA extraction was carried out using 50 mg of bone powder, obtained by grinding the densest part of each petrous bone with pestle and ceramic mortar, following the protocol of ^38^, with reduced centrifugation speeds as described in ^39^. Prior to library preparation, each DNA extract was quantified with the Qubit 2.0 fluorometer with high sensitivity reagents (Thermo Fisher Scientific) by using one microliter out of 25 μL extract. To support the validity of the measurements, positive and negative controls were also measured. The degradation process of ancient DNA produces the deamination of cytosine to uracil residues. DNA extracts were treated with Uracil-DNA Glycosylase to remove the uracil residues alongside Endonuclease VIII to cleave DNA strands at the resulting abasic sites, that otherwise would have obstructed polymerase extension during library preparation. In later experiments, Illumina single-stranded libraries were built following the protocol of ^40^, with a reduced concentration of Circligase II as described in ^39^. qPCR was used to estimate the optimal number of library indexing amplification PCR cycles as described in ^40^ and ^39^. A volume of 80 μL including 20 μL template library, Accuprime Pfx DNA polymerase and tailed-primers including eight base-pair indexes were used for Indexing PCR to generate dual-indexed library molecules. Amplified libraries were purified using commercial silica spin-columns (Qiagen MinElute). Prior to single-end sequencing on Illumina platforms, library concentration and length distribution were quantified using Qubit 2.0 and 2200 TapeStation (Agilent Technologies) respectively.

### Section 3. Genome sequencing and bioinformatic processing

Whole genome shotgun sequencing was performed on an Illumina NextSeq 500 sequencing platform at the Postdam Genomics Group facility. We obtained 75bp single-end reads using the NextSeq 500/550 High Output Kit v2 (75 cycles) sequencing kit, following the procedures described in ^41^.

Raw reads were trimmed with cutadapt v1.12 ^42^, requiring a minimum overlap of one base, and reads shorter than 30 bp were discarded. Processed reads were mapped to the appropriate reference assembly using the aln algorithm in BWA v0.7.17 with a mismatch threshold of 0.04 (-n 0.04) ^43^. For nuclear DNA, reads were mapped to the brown bear reference genome assembly UrsArc2.0 (*Ursus arctos*; RefSeq accession GCF_023065955.2 ^44^). For mitochondrial DNA, reads were mapped to the *Ursus spelaeus* mitochondrial reference genome sequence GenBank EU327344 ^44,45^. Mapped reads were filtered for mapping quality (MAPQ > 30), sorted and indexed with SAMtools v1.3.1 ^46^, and PCR duplicates were removed with samtools rmdup -s. Mapping statistics, including total reads used for mapping, mapped reads, uniquely mapped reads, duplication rate, endogenous content, mean depth and total mapped bases, were calculated (Supplementary Dataset S1). Ancient DNA authenticity was assessed from fragment-length distributions and cytosine-deamination patterns using mapDamage 2.0 ^47^ (Fig. S1).

### Section 4. Mitochondrial genome reconstruction and analyses

Consensus mitochondrial sequences were generated for each individual using ANGSD v. 0.935 ^48^. The mitochondrial consensus calling only considered read mapping and phred base quality scores >30, using the option -doFasta 3 that takes into account bases with highest effective depth ^49^.

The dataset comprised 35 aligned mitochondrial DNA (mtDNA) genomes representing two cave bear clades: *ingressus* and *spelaeus* (see Supplementary Dataset S2 for details). The repetitive region of the D-loop was excluded because it could not be reliably reconstructed and aligned. The resulting alignment had a length of 16,926 nucleotides and is publicly accessible, accompanied by positional coordinates for all mitochondrial elements, via the Dryad database.

#### Radiocarbon dates and molecular tip-dating

The sample from A Ceza Cave (Spain) was dated at Beta Analytic, and two samples from Hohle Fels (Germany) were dated at the Centre for Isotope Research, University of Groningen (see Supplementary Data S2). The radiocarbon dates were calibrated at the 2-sigma level using OxCal v. 4.4.4 ^50^ and the IntCal20 atmospheric calibration curve ^51^. The analysis further included 26 published radiocarbon dates, including dates from previously published Romanian cave bear individuals used in genomic analysis here and from additional published individuals (see Supplementary Dataset S2 for details). The ages of the eight remaining samples without radiocarbon dates were estimated using Bayesian phylogenetic tip dating ^52^, a methodology that has been demonstrated to yield accurate age estimations for cave bears in prior studies ^53^.

Data partitioning and selection of substitution models were conducted using IQ-TREE 2 v. 2.2.2.6 ^54^. The optimal partitioning scheme was determined through ModelFinder ^55^ and partition models ^56^, employing the Bayesian Information Criterion (BIC) with linked branch lengths and the greedy search algorithm (Table S2).

Mitochondrial tip-dating analyses were conducted independently for each sample using BEAST version 1.10.4 ^56,57^. Median radiocarbon (^14^C) dates were employed as calibration points (see Supplementary Dataset 2). Input files for BEAST were generated utilizing BEAUti version 1.10.4. Partitions and clock models were specified as unlinked and an uncorrelated relaxed clock model with a lognormal distribution was employed as the clock type ^58^. To account for fluctuations in effective population size over the temporal scale of the phylogeny, a piecewise-constant coalescent Bayesian Skyline population model was implemented ^59^, comprising 10 groups and initialized with a random starting tree.

Uniform prior distributions were assigned to the relaxed clock mean for each model, constrained within a range of 0 to 2.0 × 10⁻⁷ mutations per million years, and a standard deviation of rate heterogeneity prior of 5.0 × 10⁻⁹. For each tip date, its posterior distribution was sampled using a uniform, non-informative prior spanning from 0 to 1 million years BP. The length of the Markov Chain Monte Carlo (MCMC) was set to 5.0 × 10^8^ and samples were taken every 1.0 × 10^4^ generations and the run was conducted long enough to ensure sufficient sampling of all parameters (ESS > 200), as evaluated using the software Tracer v. 1.7.2 ^60^, with a burn-in phase of 10% taken into account.

We also evaluated the accuracy of this tip dating method by performing a cross-validation procedure ^53^, where the age of each of the 27 radiocarbon-dated samples was individually estimated using the other 26 radiocarbon-dated samples in the dataset (see Fig. S2). For samples without direct radiocarbon dates, tip ages were first estimated individually. The resulting median age estimates were then used as fixed tip ages in a joint analysis including all individuals. The maximum clade credibility tree was obtained from the posterior sample of trees using TreeAnnotator v. 1.10.4 ^61^ and visualized with FigTree v. 1.4.4 (Andrew Rambaut, University of Edinburgh; Fig. S3).

### Section 5. Nuclear genome reconstruction and analyses

#### Phylogenetic dating analyses in IQ-TREE

For phylogenetic dating analyses in IQ-TREE, individual genome consensus FASTA files were first generated from allele counts using Consensify ^62^available at https://github.com/jlapaijmans/Consensify). This involves randomly sampling three high quality bases from the read stack at each genomic position and calling a majority-rule consensus. If only two bases are present, but they agree, then that base is also called. Allele counts and depth distributions were generated with ANGSD using -doCounts 1 and -doDepth 1, retaining bases with quality ≥30 and reads with mapping quality ≥30, trimming one base from read ends, and restricting the analysis to autosomal scaffolds. Positions with coverage > 95th percentile of depth were identified from the depth analyses and masked as N. A multi-FASTA genome alignment of variable sites was generated from individual genome consensus fastas using ReduCTor, a scaffold-by-scaffold reduction script within the Consensify workflow ^62^. Individual scaffold alignments were extracted using samtools faidx ^46^, filtered with ClipKIT in gappy mode using a maximum missing-data threshold of 30% ^63^, reformatted with seqtk, and concatenated into final reduced alignments. Reduced alignments were then processed with Core-SNP-filter (coresnpfilter available at https://github.com/rrwick/Core-SNP-filter/releases) to remove invariant positions.

Dated autosomal, X-chromosomal and mitochondrial maximum-likelihood phylogenies were calculated in IQ-TREE using sample ages (radiocarbon dates or mitochondrial tip dates) as tip dates. Because the autosomal and X-chromosomal alignments contained only variable sites, ascertainment-bias correction (+ASC) was included in their substitution models. The autosomal tree was inferred under the TPM2+ASC+R2 model, and the X-chromosomal tree under the TPM3u+F+ASC+R2 model, selected with modelfinder implemented in IQ-tree. For the mitochondrial tree, ascertainment-bias correction was not applied because invariant sites were retained in the mitogenome alignment. Node support for all trees was assessed with 1,000 ultrafast bootstrap replicates. The Caucasus brown bear sample was specified as the outgroup.

#### Principal components analysis

Principal components analysis (PCA) was used to investigate relationships among individuals avoiding any assumptions of their underlying population structure. An allele covariance matrix was calculated in ANGSD v. 0.935 ^48^. Sites with global coverage above the 95th percentile were excluded using -setMaxDepth. For all analyses, we applied a minimum base quality of 30 (-minQ 30), a minimum mapping quality of 30 (-minMapQ 30), removed transitions (-rmTrans 1), and retained only sites with data in at least 14 individuals (-minInd 14), allowing approximately 30% missing data, consistent with the threshold used for the reduced phylogenetic alignments.

Principal component analyses were performed separately for autosomal and X-chromosomal data. Major and minor alleles were inferred from genotype likelihoods (-GL 1, -doMajorMinor 1), assuming biallelic sites, and variable sites were retained using a minimum allele-frequency threshold of 0.1 (-minFreq 0.1) to reduce the influence of singletons and potential sequencing errors. ANGSD was used to select a single high quality base at each filtered variable position (-doIBS 1) and generate a covariance matrix (-doCov 1), which were used for PCA using base R functions (R Core Team, 2018).

#### Admixture and lineage differentiation using D statistics

Gene flow among cave bear populations was investigated using D-statistics, which test for asymmetry in shared derived alleles among four taxa arranged as (((P1, P2), P3), O) ^64^. In this framework, P1 and P2 represent two ingroup individuals or populations, P3 represents a potential admixing population to be tested for excess allele sharing with either P1 or P2, and O is an outgroup used to infer the ancestral allele. Significant deviations of D from zero indicate asymmetric allele sharing between P3 and either P1 or P2, consistent with gene flow.

To reduce biases associated with uneven sequencing coverage and high error rates associated with single read sequencing which is known to mislead D statistic analysis, the haploid consensus FASTA sequences generated using the Consensify method ^62^ described above were used for this analysis. D-statistics were calculated using the Admixture toolkit, including the C++ program D_stat.cpp and associated scripts D-stat_parser.py and weighted_block_jackknife.py ^24,65^ (available at https://github.com/jacahill/Admixture). All combinations of three ingroup individuals or populations consistent with the inferred tree topology were tested against the *eremus* outgroup. D-statistics were computed in 5 Mb blocks, and the resulting .dstat files were processed with D-stat_parser.py to extract D-statistics and counts of ABBA and BABA sites. Statistical significance was assessed using weighted_block_jackknife.py, which estimates standard errors by weighted block jackknifing across genomic blocks. Z-statistics were calculated as the D-statistic divided by its jackknife standard error, and absolute Z-scores greater than 3 were considered statistically significant (Fig. 4 and Supplementary Dataset S3).

## Supporting information

DataS1_maping_statistics

DataS2_dataset

DataS3_D-statistics_results

## Acknowledgements

The authors thank Viorel Traian Lascu; Tudor Rus and Speodava Caving Club for help during fieldwork. We acknowledge the support of the Supercomputing Wales project, which is part-funded by the European Regional Development Fund (ERDF) via the Welsh Government.

## Contributions

I.N.M., M.H. and A.B. conceived the study. I.N.M., J.G. and F.A. and A.G.-V. performed the laboratory work. I.N.M., J.G., A.H. and A.C. performed read mapping, consensus generation, and phylogenetic analyses. J.G. conducted tip-dating analyses and cross-validation tests. I.N.M. performed PCA and D-statistics with input from J.G., J.L.A.P. and A.B. I.N.M., S.M., N.C., M.R., A.G.-d’A. and A.G.-V. performed the sampling and identification of cave bear remains. I.N.M. wrote the original draft with input from J.G. and A.B. All authors contributed to review and editing. I.N.M., S.M., A.G.-d’A., A.M., H.B., L.D., M.H. and A.B. contributed resources. M.H. and A.B. supervised the work. I.N.M., M.H. and A.B. contributed funding acquisition and project administration.

