## Supplementary information for "Ancient genomes reveal lineage turnover within a connected European cave bear metapopulation"


Meleg *et al.*


**This file includes:**

Figures S1 to S4

Tables S1 and S2

Supplementary data 1 to 3 (excel spreadsheets)

References

#### Figures

**Supplementary Figure S1.** MapDamage profiles and fragment length distributions for the samples generated in this study.

**Supplementary Figure S2.** Bayesian tip-dating cross-validation analysis.

**Supplementary Figure S3.** Time-calibrated mitochondrial phylogeny.

**Supplementary Figure S4.** Kernel density estimate (KDE) plots showing posterior age estimates for samples without direct radiocarbon dates.

#### Tables

**Supplementary Table S1.** Details of the cave bear samples included in this study.

**Supplementary Table S2.** Optimal partitioning scheme selected for the mitochondrial DNA dataset.

#### Supplementary Data

**Supplementary Data S1.** Mapping statistics for the samples included in the dataset. For nuclear DNA, reads were mapped to the brown bear reference genome assembly UrsArc2.0 (*Ursus arctos*; RefSeq accession GCF_023065955.2).

**Supplementary Data S2.** This dataset comprises a total of 35 mitochondrial DNA genomes. This dataset includes $^{14}C$-dated mitochondrial sequences ($n = 27$) and an additional eight samples (indicated with *) where the median ages (and 95% CIs) were estimated through Bayesian tip dating. Colours of the Romanian samples correspond to the identified time-related populations. Please refer to the attached Excel table. Radiocarbon ($^{14}C$) dates were calibrated at $2\sigma$ (95.4% probability) using OxCal v4.4.4 (Bronk Ramsey, 2021) and the IntCal20 Northern Hemisphere atmospheric calibration curve (Reimer et al., 2020).

**Supplementary Data S3.** D-statistics results for all tested combinations.

### Supplementary Figures

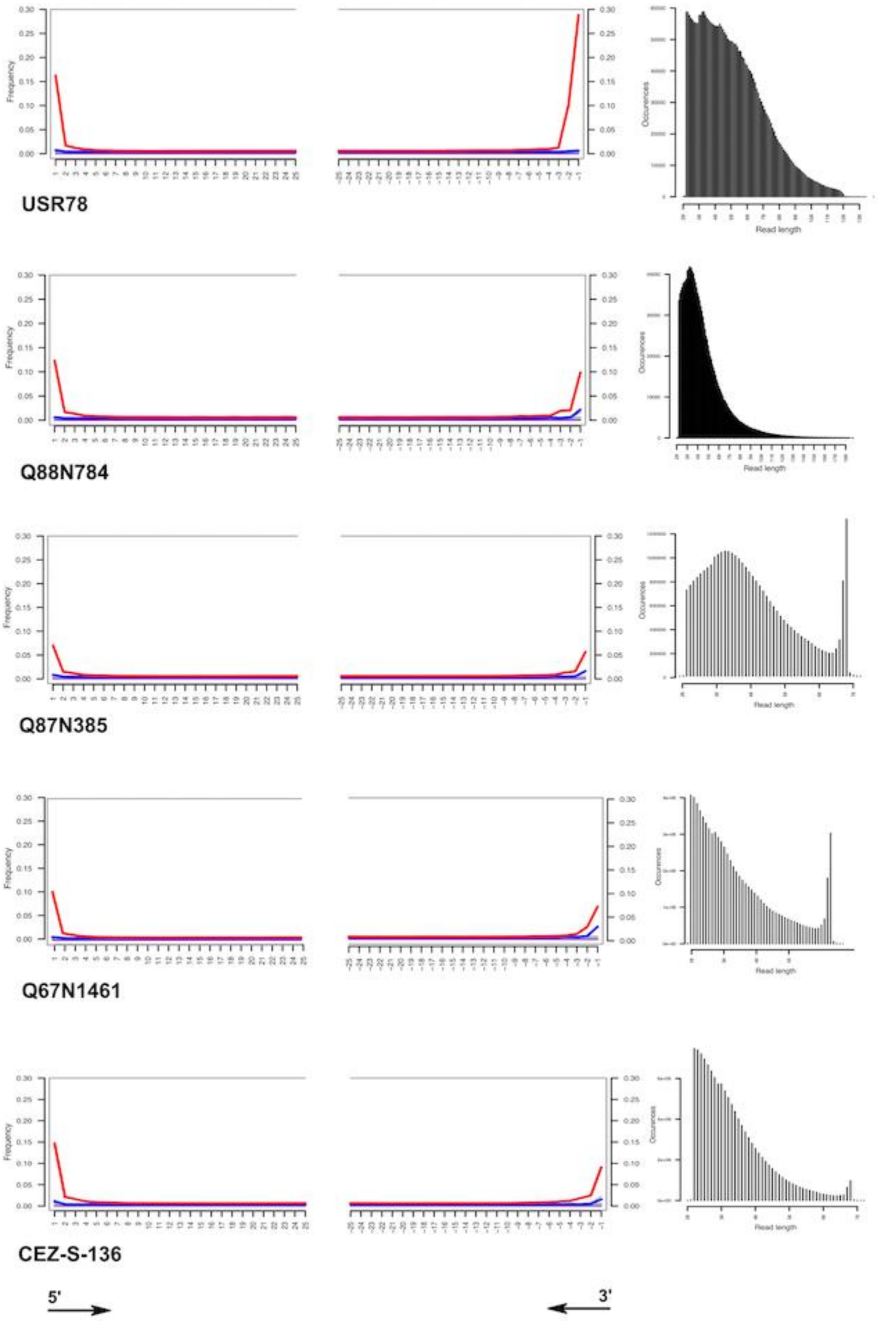



**Fig. S1.** Cytosine deamination patterns tracked as overabundance of C to T substitutions at the ends of European cave bear sequencing reads proving the ancient DNA nature of results. X axes: nucleotide position along the ancient DNA fragment, with 5’ and 3’ fragments end indicat. Y axes: the frequency of C to T deamination rate (red lines) and the G to A rate (blue lines). Single-read length distributions for each sample are shown to the right, determined from the lengths of merged reads mapped to the polar bear reference. The minimum read length for mapping was 30bp, resulting in truncation of the distribution at this length.

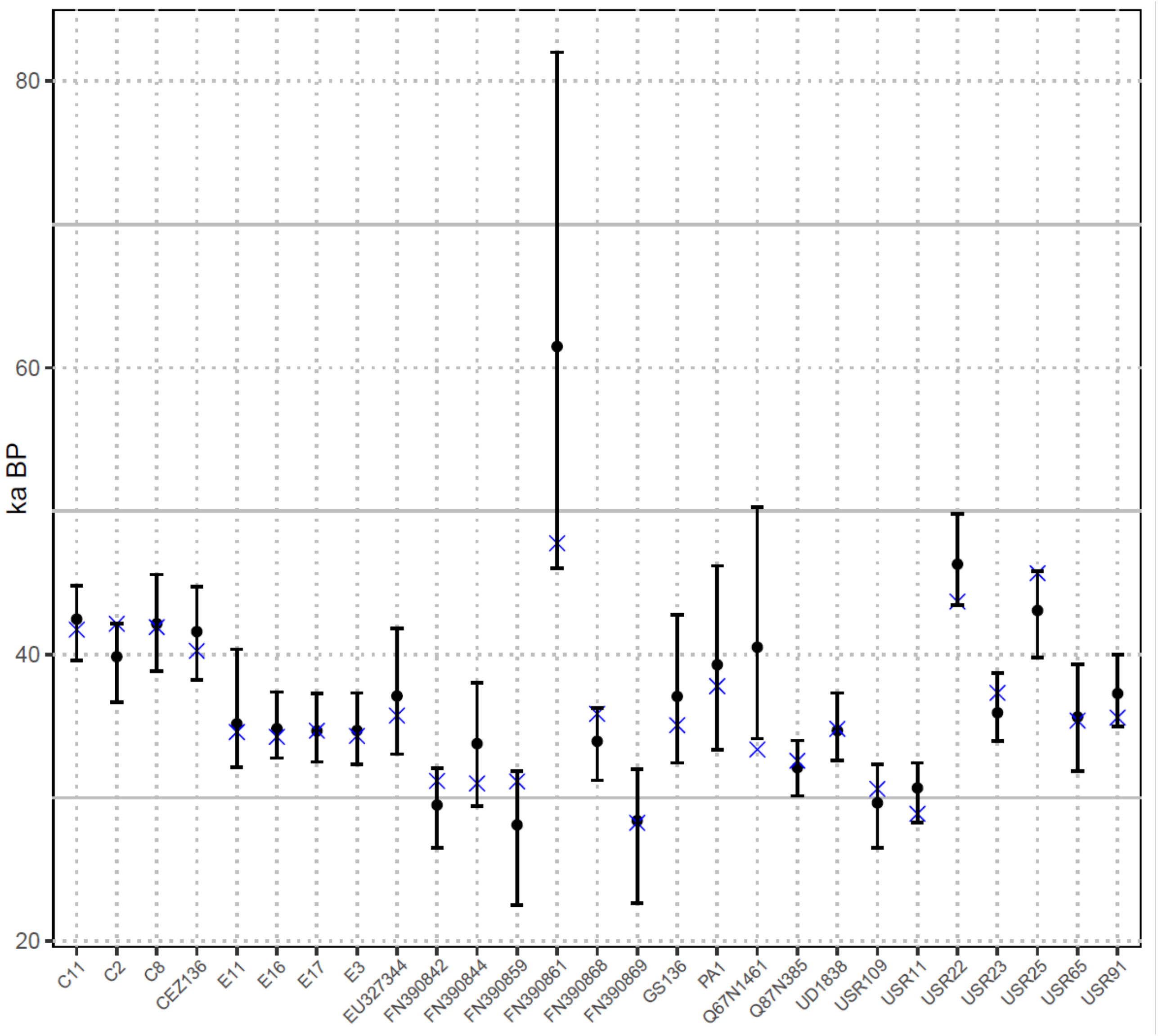


**Fig. S2.**

Bayesian tip dating cross-validation. Blue crosses represent median calibrated $^{14}C$ ages, while black dots indicate the median tip date for each sample estimated using the other 26 $^{14}C$ dates. The error bars show 95% credibility intervals. Overall, estimated ages closely match the $^{14}C$ dates, confirming the method’s accuracy, except for one sample, Q67N1461, where the $^{14}C$ age falls outside the 95% credibility interval. However, the estimated date for this sample is very close to the interval boundary. Our findings align with Fortes et al. (2016), who proved the reliability of phylogenetic tip-dating by using median $^{14}C$ dates as calibration in a cave bear and brown bear dataset. Additionally, by increasing the number of Romanian samples, we expanded the molecular sequences data within this clade, which helped resolve the discrepancy between the $^{14}C$ age and the phylogenetic estimated age of the previously published Romanian PA1 sample from the Arnăuților cave (Fortes et al. 2016).

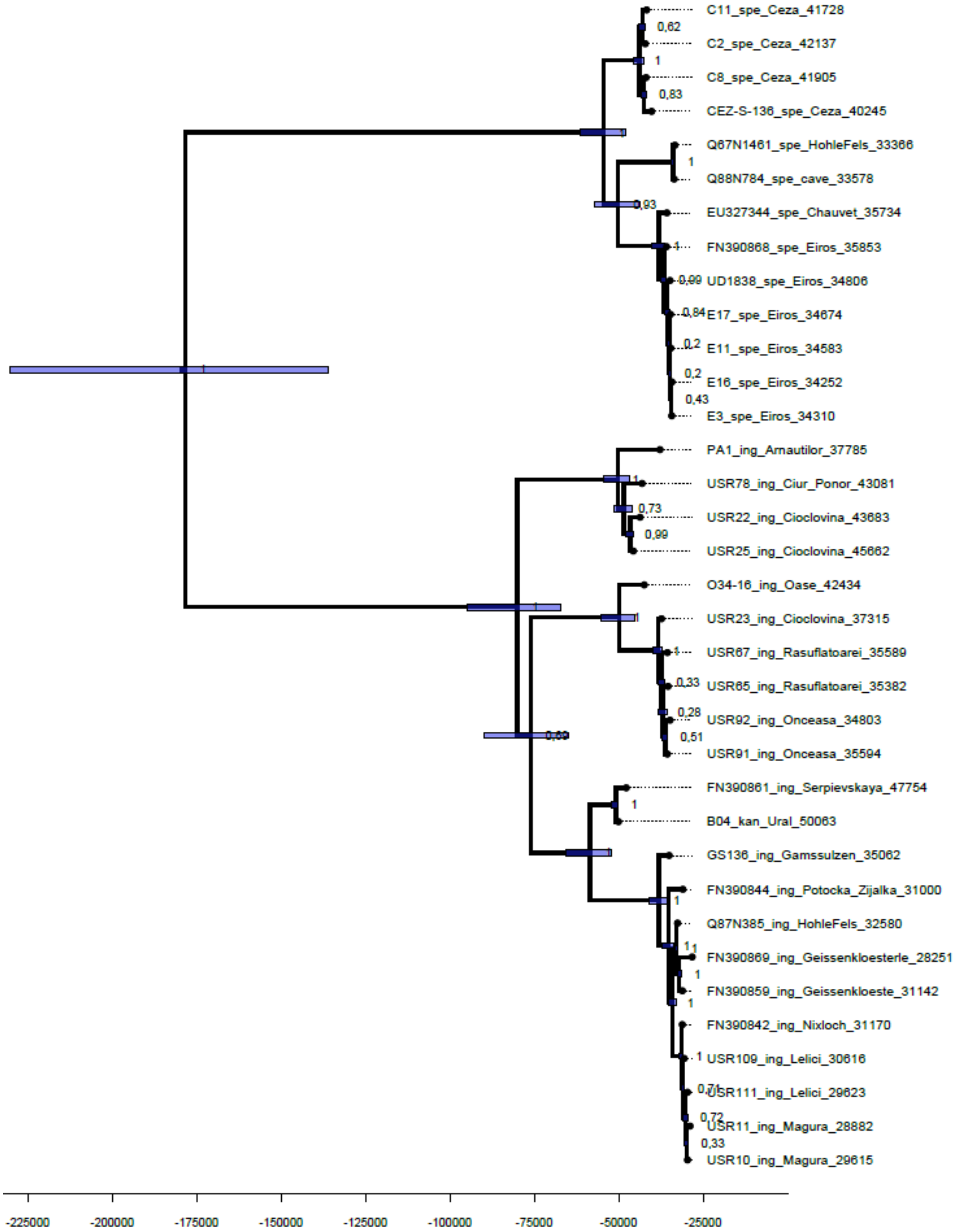


**Fig. S3**

Time-calibrated phylogeny. The scale at the bottom represents thousands of years before present (ka BP). Branch labels show Bayesian posterior probabilities for each clade. Nodes are positioned at the median estimated divergence times, with bars indicating the 95% highest posterior density (HPD) intervals. Black dots mark the estimated ages. European samples generated in this study are marked with an asterisk, while Romanian samples are color-coded based on their assigned time-related populations. Using complete mitochondrial genomes, this Maximum Clade Credibility Tree illustrates three Romanian time-related clades, where samples from various caves and even different geographic regions or massifs form monophyletic groups. The young Romanian population, along with one sample from the Ach Valley (Q87N385), is nested within a clade that includes other European cave bears, whereas the middle-aged and old Romanian populations form separate distinct groups. The three samples from Germany (Ach Valley) belong to two different mitochondrial clades, *spelaeus* and *ingressus*.

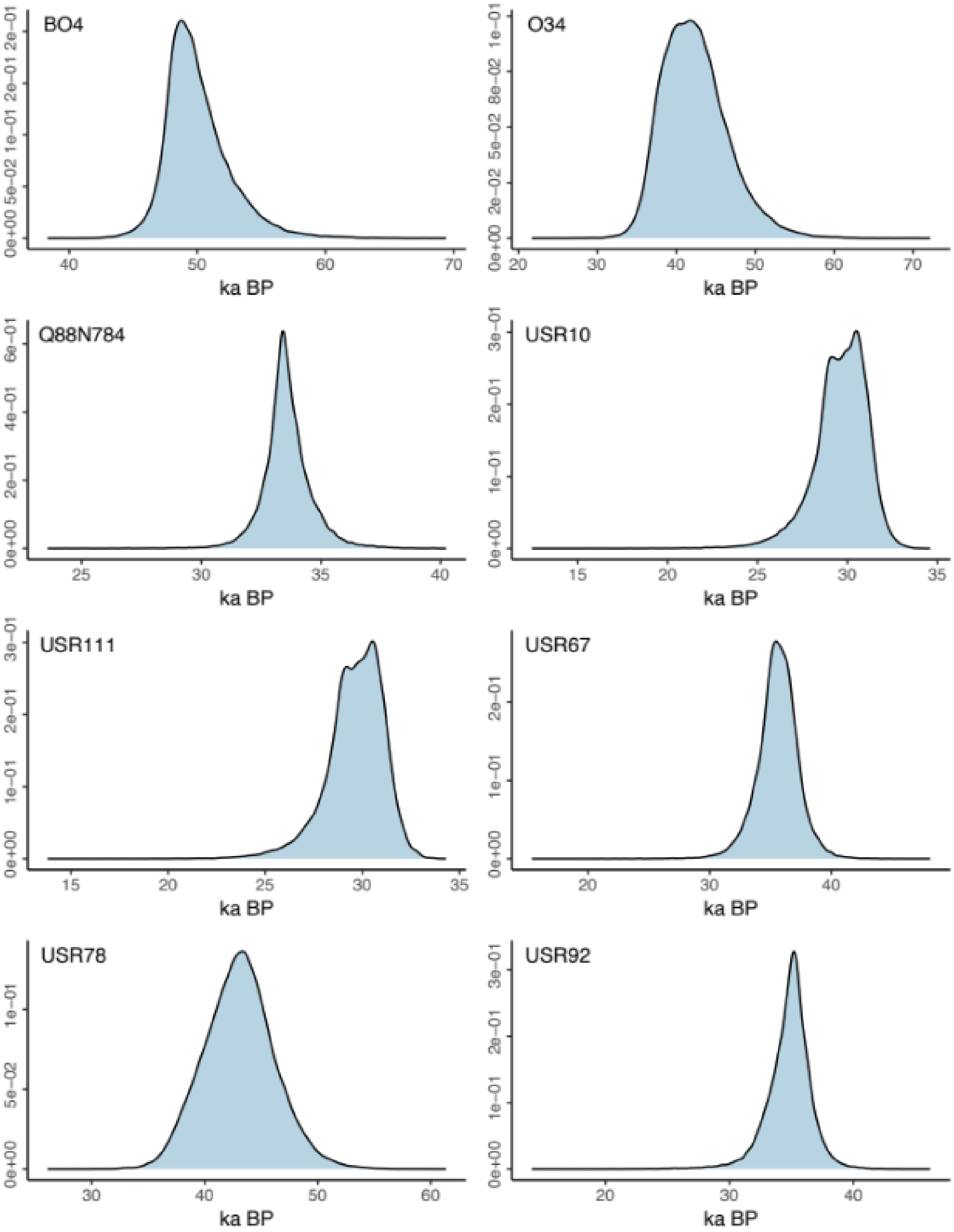


**Fig. S4.**

Kernel density estimate (KDE) plots showing posterior age estimates for samples without 14C dates.

### Supplementary Tables

#### Table S1.

Detailed IDs and origins of cave bears used and sequenced in this study. DS and SS are double-stranded and single-stranded libraries, respectively.

| Taxon | Sample ID | Code used in figures | Library type | Site | Country | Reference |
| --- | --- | --- | --- | --- | --- | --- |
| *praekudarensis* | KU1 | KU1_praekudarensis | SS | Kudaro 1 | Georgia | Barlow et al. 2021 |
| *kudarensis* | HV74 | HV74_*kudarensis* | DS/SS | Hovk 1 | Armenia | Barlow et al. 2018 |
| *eremus* | WK01 | WK01_*eremus* | SS | Windischkopf | Austria | Fortes et al. 2016; Barlow et al. 2018 |
| *ingressus* | GS136 | AT_*ing*_hap | DS/SS | Gamssulzen | Austria | Fortes et al. 2016; Barlow et al. 2018 |
| *kanivetz* | B04 | B04_*kanivetz* | SS | Medvezhiya | Russia | Barlow et al. 2021 |
| *rossicus* | B05 | B05_*rossicus* | SS | Kizel | Russia | Barlow et al. 2021 |
| *spelaeus* | UD1838 | ES1_*spe*_hap | SS | Eirós | Spain | Fortes et al. 2016; Barlow et al. 2018 |
| *spelaeus* | CEZ-S-136 | ES2_*spe*_hap | SS | Ceza | Spain | This study |
| *ingressus* | USR22 | USR22 | SS | Cioclovina | Romania | Meleg et al. 2025 |

| | | | | | | |
|---|---|---|---|---|---|---|
| *ingressus* | USR25 | USR25 | SS | Cioclovina | Romania | Meleg et al. 2025 |
| *ingressus* | USR78 | USR78 | SS | Ciur Ponor | Romania | This study |
| *ingressus* | O34-16 | O34-16 | SS | Oase | Romania | Henneberger et al. 2025 |
| *ingressus* | USR23 | USR23 | SS | Cioclovina | Romania | Meleg et al. 2025 |
| *ingressus* | USR65 | USR65 | SS | Răsuflatoarei | Romania | Meleg et al. 2025 |
| *ingressus* | USR67 | USR67 | SS | Răsuflatoarei | Romania | Meleg et al. 2025 |
| *ingressus* | USR91 | USR91 | SS | Onceasa | Romania | Meleg et al. 2025 |
| *ingressus* | USR92 | USR92 | SS | Onceasa | Romania | Meleg et al. 2025 |
| *ingressus* | USR10 | USR10 | SS | Măgura | Romania | Meleg et al. 2025 |
| *ingressus* | USR11 | USR11 | SS | Măgura | Romania | Meleg et al. 2025 |
| *ingressus* | USR109 | USR109 | SS | Lelici | Romania | Meleg et al. 2025 |
| *ingressus* | USR111 | USR111 | SS | Lelici | Romania | Meleg et al. 2025 |
| *ingressus* | Q87N385 | DE1_*ing*_hap | SS | Hohle Fels, Ach Valley | Germany | This study |
| *spelaeus* | Q67N1461 | DE2_*spe*_hap | SS | Hohle Fels, Ach Valley | Germany | This study |
| *spelaeus* | Q88N784 | DE3_*spe*_hap | SS | Hohle Fels, Ach Valley | Germany | This study |

**Table S2.**

Optimal partition scheme selected for the mitochondrial DNA dataset. This scheme was implemented in the downstream phylogenetic analyses, which include Bayesian tip dating and the construction of the final Maximum Clade Credibility (MCC) tree.

| Partition | Model | Mitochondrial DNA elements |
| --- | --- | --- |
| 1 | HKY + I | 16s_pt2, Met, ND2_CP1, Trp, Ala, Asn, Cys, COX1_CP1, Ser1, COX2_CP1, Lys, ATP8_ATP6_CP3, Gly, Arg, ND4_CP1, Leu2, ND5_CP1, Glu, CYTB_CP1, Pro, Phe, 12s, Val, 16s_p1 |
| 2 | HKY + I | Leu1, Ile, Gln, Tyr, COX1_CP3, Asp, COX2_CP3, ATP8_ATP6_CP2, COX3_CP3, ND3_CP3, ND4L_CP3, His, Ser2, ND6_CP3, Thr, D-loop |
| 3 | HKY + I | ND1_CP1, ND1_CP2, ND2_CP2, COX1_CP2, COX2_CP2, ATP8_ATP6_CP1, COX3_CP1, COX3_CP2, ND3_CP1, ND3_CP2, ND4L_CP1, ND4L_CP2, ND4_CP2, ND5_CP2, ND6_CP2, CYTB_CP2 |
| 4 | HKY + G4 | ND1_CP3, ND2_CP3, ND4_CP3, ND5_CP3, ND6_CP1, CYTB_CP3 |
